# Chronic intermittent low-dose 1P-LSD treatment produces selective improvements in motor and cognitive function in aged mice

**DOI:** 10.64898/2026.12.01.770587

**Authors:** Ferns L. Andrew, Sumien Nathalie

## Abstract

Aging is associated with declines in motor and cognitive function, and few truly effective interventions are available to address them. Serotonergic psychedelics have been proposed as candidate therapeutics, in part because of their neuroplastic effects. They may also act on inhibitory interneurons, a population that loses function with age, and it remains unclear whether doses low enough to avoid acute behavioral disruption produce any functional benefit. In this study, we investigated the effects of chronic intermittent low-dose 1-propionyl-lysergic acid diethylamide (1P-LSD), a prodrug of lysergic acid diethylamide (LSD), on motor, cognitive and affective function in aged C57BL/6 mice. Mice were treated for 90 days beginning at 18 months of age, with dosing initiated 45 days before behavioral testing and continued throughout. Treatment with 1P-LSD improved balance on the bridge walking task and improved cognitive flexibility during active avoidance reversal, reducing both trials to criterion and perseverative errors. Conversely, 1P-LSD had no effect on anxiety-like behavior, coordinated running, spatial or working memory, spontaneous locomotion, or contextual and cued fear conditioning. Our study indicates that intermittently administered low-doses of 1P-LSD improved selective domains of motor and cognitive function in aged male and female mice and supports further investigation of this dosing regimen as an intervention for age-related functional decline.

## Introduction

As populations age, age-related cognitive and motor decline is becoming an increasingly important health challenge. Declines in executive function, memory, gait, balance, and coordination reduce independence and quality of life, highlighting the need for interventions that promote healthy brain aging.^1,2,3,4,5^

Current therapeutic approaches are largely limited to lifestyle strategies, including physical activity, healthy eating, and cognitive training.^6^ Pharmacological interventions are available for Alzheimer’s disease (AD), but no approved therapies exist for cognitive decline associated with normal aging or non-AD mild cognitive impairment.^7^ Compounds such as neuropeptides, natural plant products, phosphodiesterase inhibitors, and even psychostimulants like amphetamines have been tested with varying degrees of success, but still none have reached FDA approval.^7^ There is a need for an efficacious intervention that is suitable for administration in older adults.

Age-related deficits in cognitive and motor processes are associated with reduced synaptic plasticity,^8^ altered neurotransmitter levels,^9^ weakened network connectivity,^10^ and region-specific changes to interneuron function and inhibitory signaling.^11^ Impaired inhibitory signaling is of particular interest because it is associated with both cognitive and motor decline.^12,13^ In the hippocampus, loss of somatostatin-expressing interneurons in the dentate hilus differentiates memory-impaired aged rats from age-matched animals with unimpaired cognition.^14^ Reduced inhibitory control promotes hippocampal hyperexcitability and memory impairment, whereas preservation of postsynaptic inhibition is associated with better performance on hippocampal-dependent tasks.^15^ Enhancing gamma-aminobutyric acid (GABA)-A receptor signaling improves memory in aged rats with memory impairments,^16^ while disrupting hippocampal GABAergic inhibition impairs memory and attention.^12,17^ Motor decline follows a similar pattern, where reduced GABA-A inhibition in older adults is associated with impaired balance,^13^ and reduced firing of cerebellar inhibitory neurons contributes to age-related impaired motor coordination.^18^ Collectively, these findings suggest that deterioration of inhibitory signaling is a convergent feature of age-related cognitive and motor decline, making it a potential therapeutic target.

Classical psychedelics such as psilocybin (a hallucinogenic mushroom-derived prodrug of the active compound psilocin) and lysergic acid diethylamide (LSD) act primarily at the serotonin 2A receptor (5-HT2A), a G-protein coupled receptor (GPCR) found on a variety of cortical and subcortical cell types, including, but not limited to, glutamatergic pyramidal neurons and GABAergic inhibitory interneurons.^19,20^ In addition to their psychoactive effects, these compounds promote neuroplasticity, regulate transcriptional programs, and reduce neuroinflammatory response, processes that are disrupted during aging.^21–25^

Most clinical research with psychedelics investigates the acute response using single administration of moderate to high doses, with relatively short follow-ups of their persistent effects.^26–28^ Direct evidence in aged animals or older humans remains limited, with few studies directly examining behavioral outcomes in advanced age.^29,30^

Repeated low-dose administration may offer advantages over single high dose exposure by providing sustained receptor engagement while avoiding the pronounced behavioral effects associated with psychedelic doses. Low dose LSD is well tolerated in healthy adults, including older adults, as are intermittent dosing schedules, required to avoid tolerance due to rapid 5-HT2A receptor desensitization.^31–33^ Because 1-proprionyl-LSD (1P-LSD) is rapidly converted to LSD in vivo and produces similar pharmacological effects, it was selected for the present study.^34–37^

This study examined the effects of chronic, intermittent, low-dose 1P-LSD on cognitive and motor function in aged male and female mice. We hypothesized that treatment would improve performance on behavioral measures most dependent on inhibitory control.

## Materials and Methods

### Animals

Male (16-month-old) and female (14-month-old) C57BL/6JNia mice were obtained from the National Institute on Aging (NIA, Bethesda, MD) Aged Rodent Colony, and aged in-house until they reached the target age of 18 months for treatment onset. Mice (N = 40, 20 males and 20 females) were randomly assigned to treatment groups and housed in same-sex groups of up to four per cage in a humidity- and temperature-controlled room on a 12 h light/dark cycle (lights on at 7:00 am). Food (ProLab® RMH 1800, LabDiet, #5LL2) and water were provided *ad libitum*, and no environmental enrichment was provided as it could alter behavioral outcomes.^38–40^ All animals were experimentally and drug naïve prior to the study and were implanted subcutaneously with an RFID chip (2mm x 13 mm) for individual identification. Body weights were recorded every four days throughout the study. Three animals died prior to treatment assignment, and four died during behavioral testing (1 male, 3 females; 0 vehicle, 4 1P-LSD). These deaths were spread throughout the testing period rather than clustered after the onset of dosing. Final group sizes were 18 for the vehicle group (10 males, 8 females) and 15 for the 1P-LSD group (9 males, 6 females).

### Drugs

A stock solution of 1-propionyl-lysergic acid diethylamide (1P-LSD, Cayman Chemical, cat #27727) was prepared by dissolving in DMSO (Fisher Scientific, cat #BP231-1) to a concentration of 1 mg/mL, aliquoted and stored at −20 ℃ until use. A working solution was prepared the day of injection by dissolving the stock solution in 0.9% sterile saline and filtering through a 0.2 µm syringe filter. Mice received 0.1 mg/kg 1P-LSD, the threshold dose identified in a pilot dose-response experiment using the head-twitch response (HTR) assay in a separate cohort of aged mice (Supplementary Figure 1S). We define threshold as the lowest dose that significantly increased HTR relative to vehicle. The HTR is a validated, dose-dependent behavioral readout of psychedelic activity in mice.^41^ This dose confirms *in vivo* activity while staying at the low end of the active dose range, which fits a repeated, low-dose treatment paradigm. At this dose, we did not observe the stereotyped behaviors induced by higher psychedelic doses, including retrograde walking and focal/disrupted grooming syntax (Supplementary Figure 1S).^42^ Vehicle (2.5% DMSO in 0.9% sterile saline) or 1P-LSD (0.1mg/kg) were injected intraperitoneally every fourth day. Dosing continued throughout the behavioral testing period, so 1P-LSD was administered for a total of 90 days. Because the aim was to capture the persistent, non-acute effects rather than acute drug action, doses were administered after the completion of behavioral testing on any day when a scheduled dose coincided with a testing session, otherwise they were injected at 8:00 am. Given the every fourth day dosing schedule, the minimum interval between any dose and a subsequent behavioral assessment was approximately 18 h, well beyond the acute pharmacodynamic window of 1P-LSD in rodents.^35,43^

### Behavioral Assessments

To evaluate cognitive and motor function, mice underwent behavioral testing starting 45 days after the initial injection. The testing period extended over the following 45 days and included the following assessments:

#### 1. Spontaneous locomotor activity

Spontaneous locomotion was assessed using an open field apparatus (Omnitech Electronics, model RXYZCM) and consisted of a clear acrylic enclosure (40.5 x 40.5 x 30.5 cm) surrounded by a metal frame containing photocells. The center zone was defined as a 30 x 30 cm square with edges equidistant from the perimeter. The apparatus was housed within a dimly lit (23 lux) chamber and provided 80 dB background noise. Testing consisted of 16-minute total duration wherein each mouse was allowed to freely explore the testing field while movements were tracked by the photocells and by a dedicated software program (Fusion v5.5 Superflex Edition, Omnitech Electronics, Columbus, OH). Outcome measures were total distance traveled (cm), vertical activity counts (an index of rearing behavior), and time spent in the center zone (s).

#### 2. Bridge Walking

Fine motor control, balance, and coordination were evaluated using a bridge walking task. Mice were placed at the center point on one of four acrylic bridges mounted 50 cm above a padded surface. At either end of the bridge was a platform designated as the safe zone. The bridges were of a different size (large or small) and of a different shape (square or round) on each day of testing and were designed to provide increasing levels of difficulty throughout the tests. Each testing session consisted of three trials, and performance was measured as average latency to fall (maximum time of 60 s) across all bridges. A mouse was considered in the safe zone if three out of four paws were in contact with the platform.

#### 3. Coordinated running

Motor learning and coordination were evaluated using the accelerated rotorod test (AccuRotor, Omnitech Electronics, Columbus, OH). The apparatus consisted of a horizontally mounted nylon cylinder with an outer diameter of 3.2 cm and was 35.5 cm above a padded surface. Mice were placed on the rod facing the same direction, and the rod then accelerated from 0 to 750 rpm over 150 s. Sessions consisted of four trials with a 10-minute intertrial interval (ITI), and mice were given two sessions per day, separated by 2 h, for a total of 7 sessions. Performance was measured as the latency to fall from the rotating cylinder.

#### 4. Anxiety-like behavior

The elevated plus maze (EPM) has been widely used to assess anxiety-like behavior in rodents.^44^ The commercial apparatus has the shape of a plus sign that allows for two of the arms to remain open, while the other two arms were enclosed with removable plastic walls such that the floor and surrounding environment were not visible. The arms of the maze were 30 cm long and 5 cm wide, with the same type of arms in opposition to one another (open arm opposite open arm, and vice versa). The maze arms were elevated 45 cm above the floor, and a 60-watt spotlight was situated above the maze, providing a dimly lit testing environment. Mice were placed in the center of the maze and allowed to freely explore for 5 minutes. Movement was recorded via an overhead digital camera, and time spent in each arm of the maze was recorded and processed using dedicated tracking software (ANY-maze, Stoelting, Chicago, IL).

#### 5. Active avoidance learning/cognitive flexibility

The active avoidance test is a discriminated avoidance task designed to assess various cognitive domains including associative learning, procedural memory, spatial working memory, and reversal learning (a measure of cognitive flexibility). The apparatus consists of a T-shaped acrylic maze with a start box and gate. The stem of the maze and two lateral goal arms are placed atop a stainless-steel grid floor wired for scrambled shock (0.69 mA) delivered to the feet. During the acquisition phase (session one), a preference trial is given to the animal where, after a 5 s delay, a shock is initiated and terminated when the mouse enters either of the goal arms. The opposite arm from the one initially chosen is designated the goal arm. On every subsequent trial, shock is applied 5 s after lifting of the start box gate (gate lifting serves as the discriminated stimulus), or if the animal enters the incorrect goal arm, and is discontinued upon entry into the correct goal arm. Mice remain in the correct goal arm for 10 s before returning to the holding cage for a 1-minute ITI. Performance was assessed by scoring a correct avoidance (entering the correct goal arm in < 5 s). Sessions continue as previously described until mice reach a criterion of four out of five correct avoidances, with the last two trials being correct avoidances, or until they reach a maximum of 25 trials. Mice are given a maximum of 60 s per trial. One hour after completion of the acquisition phase, the animals are given a reversal session in which the previously correct goal arm is now the incorrect arm. Performance is measured as in the acquisition phase with the addition of perseverative errors (number of turns to the previously correct arm during the reversal phase).

#### 6. Spatial learning and memory

Various forms of spatial learning and memory were evaluated using the Morris water maze and variants thereof.

##### 6a. Morris Water Maze

Prior to the spatial acquisition test, the animals were subjected to a pre-training phase, in which the mice were trained to swim and stand on a hidden platform located at the end of straight alley apparatus. Visual cues were blocked via an opaque black curtain surrounding the tank. Mice received 1 session daily (5 trials per session) for 2 days. After this pre-training, the curtain was removed and the straight alley apparatus replaced with an acrylic platform (10 cm x 10cm). Mice were allowed to navigate a circular tank (120 cm diameter, 50 cm deep) filled with water that had been colored white with non-toxic tempura paint and held at 24 ± 1 ℃ to locate the platform hidden 1 cm below the water surface. Sessions were composed of 5 trials, and each trial began by placing the mouse in one of four possible starting locations. Mice were allowed to swim until they reached the platform, or until a maximum duration of 90 s was reached. In the event the mouse did not find the platform, the experimenter would guide the mouse gently to the platform, where it would remain for 30 s before being moved to the holding cage for a 90 s ITI. The animals received 5 sessions total, the first 4 of which were performed on consecutive days. On the last trial of sessions 2 and 4, probe trials were given wherein the platform was removed (pushed below the water surface via hinge mechanism) and the mice were allowed to freely explore for 30 s, after which the platform was brought back and the mice given additional time to locate. The fifth session was performed to assess retention of the platform location and occurred approximately 60 h after the end of session 4.

##### 6b. Reversal

Twenty-four hours after the retention session, the platform was moved to an opposite quadrant and placed in a different placement from the edge than was previously used, to ensure the mice could not locate the platform simply based on distance from the side of the tank. The tests were performed in a similar manner to before, with 5 trials per session, for a total of 4 sessions. Reversal was used to assess PFC-hippocampal interactions and aspects of cognitive flexibility.

##### 6c. Match-to-sample water maze variant

To assess spatial working memory, a match-to-sample variant of the Morris water maze was employed. The tank was set up similarly to the standard Morris water maze, but a moveable platform was used, and the platform location was different every session. The animals were given only 2 trials per session, with 5 sessions total. In the initial trial (sample trial), the mouse was placed into the tank at a location far from, but not directly opposite the platform, and allowed to freely swim until the platform was located, or until the maximum duration of 90 s. The mice were allowed to rest on the platform for 30 s before being placed immediately back into the tank at the same location as before. Mice were then allowed to find the platform again, and working memory was assessed by the difference in path length between trial 2 and trial 1.

#### 7. Fear Conditioning

A fear conditioning paradigm was used to assess contextual and cued memory in which a neutral stimulus (conditioned stimulus, CS) is paired with a foot shock (unconditioned stimulus, US). Associative learning is assessed by measuring the freezing behavioral response when exposed to the environment of the CS. The apparatus consists of plexiglass walls (19 x 18 x 24 cm) that rest atop a stainless-steel floor wired for scrambled foot shock. This chamber is placed within a dimly lit (35 lux), sound-attenuated box equipped with a fan for ventilation and a white-noise generator. A digital camera is mounted above, and freezing behavior is recorded and processed via dedicated software (ANY-maze, Stoelting, Chicago, IL). The fear conditioning protocol consisted of 4 sessions. Session 1 is the conditioning context where the mouse is placed in an unfamiliar environment containing the grid floor, black and white striped walls, and a vinegar smell (5 % distilled white vinegar) for a duration of 5 minutes. During that time, the mouse is exposed to two pairings of a loud sound (2000 Hz) lasting 15 s and a foot shock (0.69 mA) occurring during the final 2 s of the CS, spaced two minutes apart. Session 2 occurs 24 h later, wherein the mouse is returned to the environment, and the CS/US pair is withheld for the entire 5-minute duration. In session 3 (1 h after session 2), the mouse is placed into a novel environment with smooth floor, grey walls and an alcohol smell (70 % ethanol) for a duration of 3 minutes. Session 4 follows immediately after without removal of the mouse from the chamber and the loud sound (CS) is presented for 3 minutes. Performance is determined by percentage of time freezing in each session.

## Statistical Analysis

Statistical analyses were performed using the software SYSTAT 13 (Version 13.1) (SYSTAT Software Inc., San Jose, CA). Data was checked for normality with Shapiro-Wilk and homogeneity of variance with Brown-Forsythe, and where both assumptions were violated, non-parametric equivalents were used. Data are presented as group mean ± standard error of the mean (SEM). Behavioral measures were analyzed with one-way ANOVA with Treatment (TX) as factor, and where appropriate, repeated-measures ANOVA was used with Day or Session as repeated measures. Homogeneity of variance for one measure of the water maze task was assessed with Brown-Forsythe. All analyses were set with an α level of 0.05. Sex-specific analyses were not performed because the study was not designed and powered to detect treatment by sex interactions. Accordingly, data from males and females were combined for primary analyses. To facilitate assessment of potential sex-related effects, graphs distinguishing individual male and female data points, and sex-disaggregated data are discussed where appropriate.

## Results

### 1. Body Weights

The effect of treatment on body weight throughout the study is presented in Figure 1. The data are plotted separately due to the difference between male and female body weights; however, the data were analyzed combined similarly to the other measures. Overall, body weights of mice changed over time, supported by an effect of Day (F_TX_(24,744)=23.968; *p*<0.001), which was mainly due to male mice progressively losing weight regardless of treatment while female body weights remained stable. Treatment with 1P-LSD did not significantly affect body weight supported by a lack of main effect ot Treatment or interaction between Day and Treatment (F_TX_(1,31)=0.769, *p*=0.387; F_TX*DAY_(24,744)=0.362, *p*=0.998).

**Figure 1.**
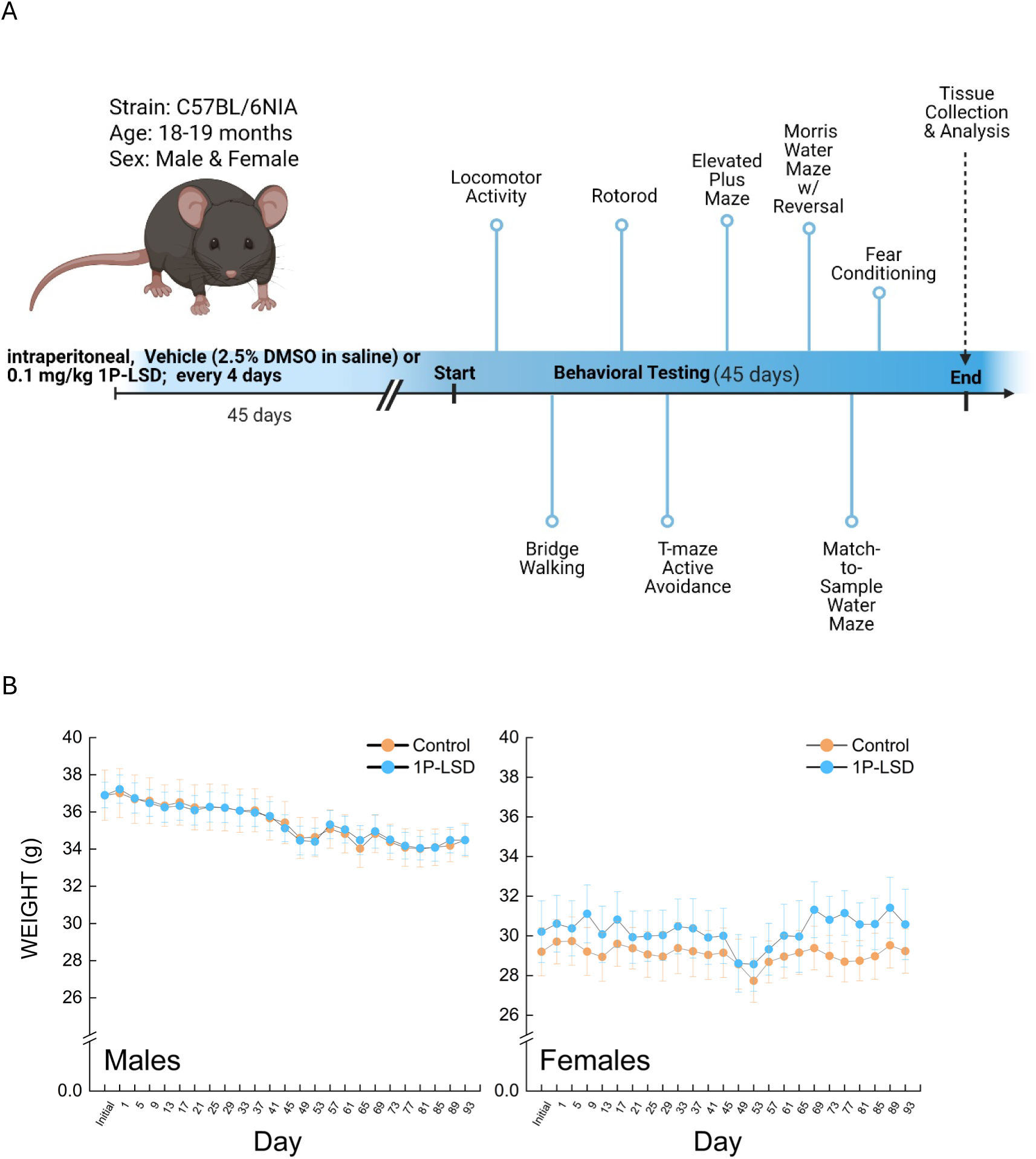
**(A)** Schematic diagram of experimental procedure. Male and female C57BL/6J mice were given intraperitoneal injections of vehicle (2.5% DMSO in 0.9% saline) or 1P-LSD (0.1 mg/kg) every fourth day for 90 days. Behavioral testing (spontaneous locomotor activity, bridge walking, coordinated running, elevated plus maze, active avoidance, Morris water maze, and fear conditioning) began 45 days after the first injection and continued over the following 45 days. Dosing continued throughout the testing period. Created in BioRender. Ferns, A. (2026) https://BioRender.com/4tly4rl. **(B) Effects of 1P-LSD on body weights.** Weights were recorded every four days in males (left panel, n = 9-10/treatment group) and females (right panel, n = 6-9/treatment group). Data are presented as mean ± S.E.M.

### 2. Spontaneous Locomotor Activity

The effects of treatment on different measures of spontaneous activity are presented in Figure 2. Mice travelled similar distances over the duration of the test, supported by a lack of treatment effect (F_TX_ (1,34)=0.235; *p*=0.631). Similarly, total rearing activity (vertical activity counts) was unaffected by treatment, supported by a lack of treatment effect (F_TX_(1,34)<0.001; *p*=0.990). Mice treated with 1P-LSD spent less time in the center compared to the controls, however it did not reach significance (F_TX_(1,34)=3.255; *p*=0.08).

**Figure 2.**
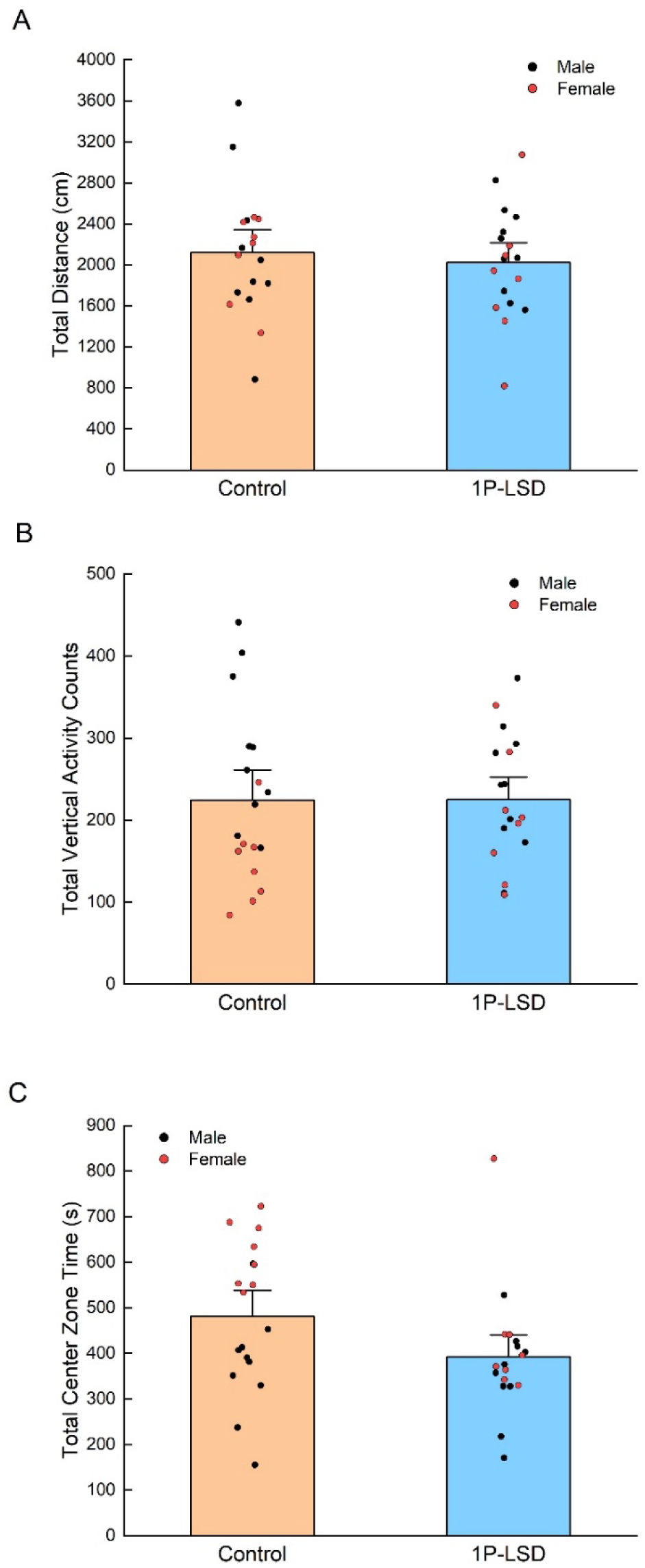
Effects of 1P-LSD on measures of spontaneous activity. Total distance travelled (A), vertical activity counts as an index of rearing (B), and time spent in the center zone (C) were measured. Data are presented as mean ± S.E.M (n = 18/treatment group). Individual male and female data points are shown as black and red symbols, respectively.

### 3. Bridge Walking and Coordinated Running

The effect of 1P-LSD exposure on balance and coordinated running in aged mice are presented in Figure 3. Overall, mice receiving 1P-LSD had higher latency to fall from the bridge compared to the controls, which was supported by a main effect of treatment (F_TX_(1,34)=14.671; *p*=0.001) (Figure 3A). Latency to fall in the coordinated running increased with training sessions, and treatment did not affect performance (data not shown). This was supported by a main effect of Session (F_SESSION_(6,204)=76.665, *p*<0.001) and lack of effect of treatment (F_TX_(1,34)=0.468, *p*=0.498); F_TX*SESSION_ (6,204)=1.04, *p*=0.387). Performance on the last session (or maximum performance) is presented in Figure 3B and no difference was observed between the experimental groups.

**Figure 3.**
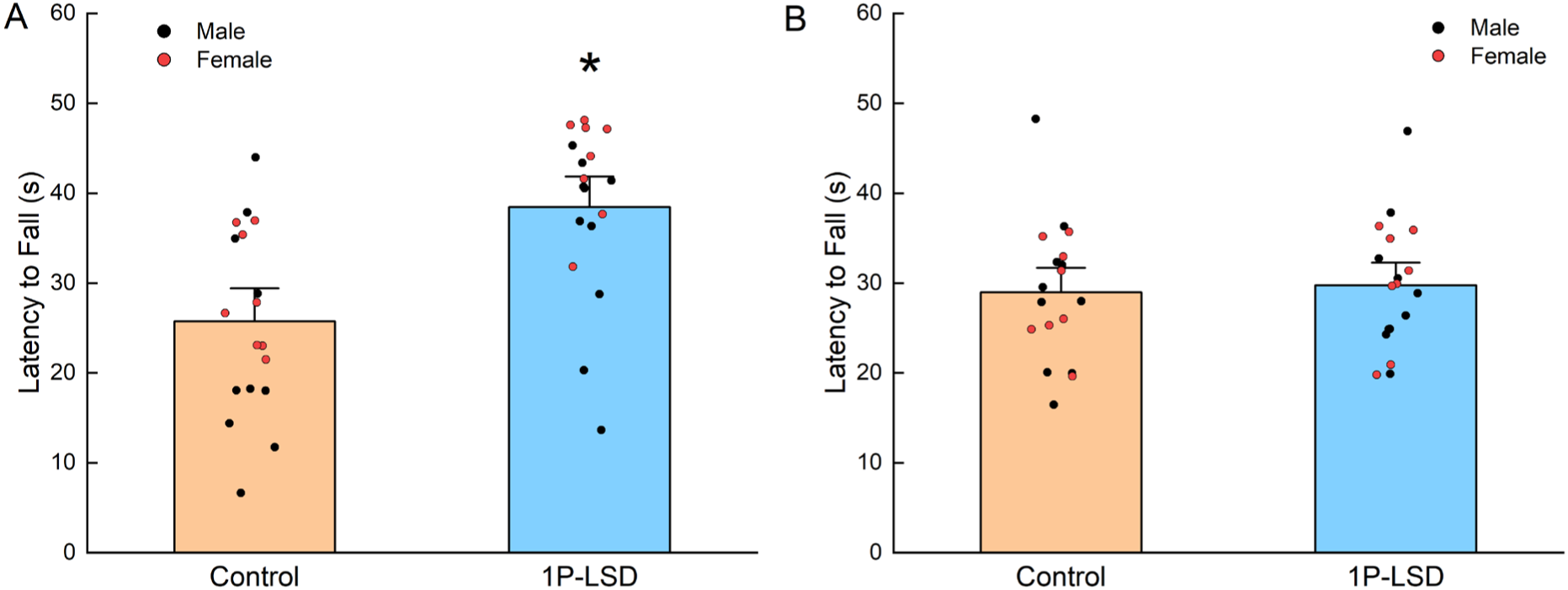
Effects of 1P-LSD treatment on balance and coordinated running. (A) Average latency to fall across four bridges of differing size and shape and (B) latency to fall on the final session of the accelerated rotorod (maximum performance). Data are presented as mean ± S.E.M (n = 16-18/treatment group). Individual male and female data points are shown as black and red symbols, respectively. * p < 0.05 versus vehicle.

### 4. Elevated Plus Maze Performance

The effect of treatment on distance travelled and time spent in open arms are presented in Figure 4. Treatment with 1P-LSD did not affect distance traveled in the elevated plus maze (F_TX_(1,32)=0.427; *p*=0.518) or time spent in the open arms of the maze (F_TX_(1,32)=1.635; *p*=0.210).

**Figure 4.**
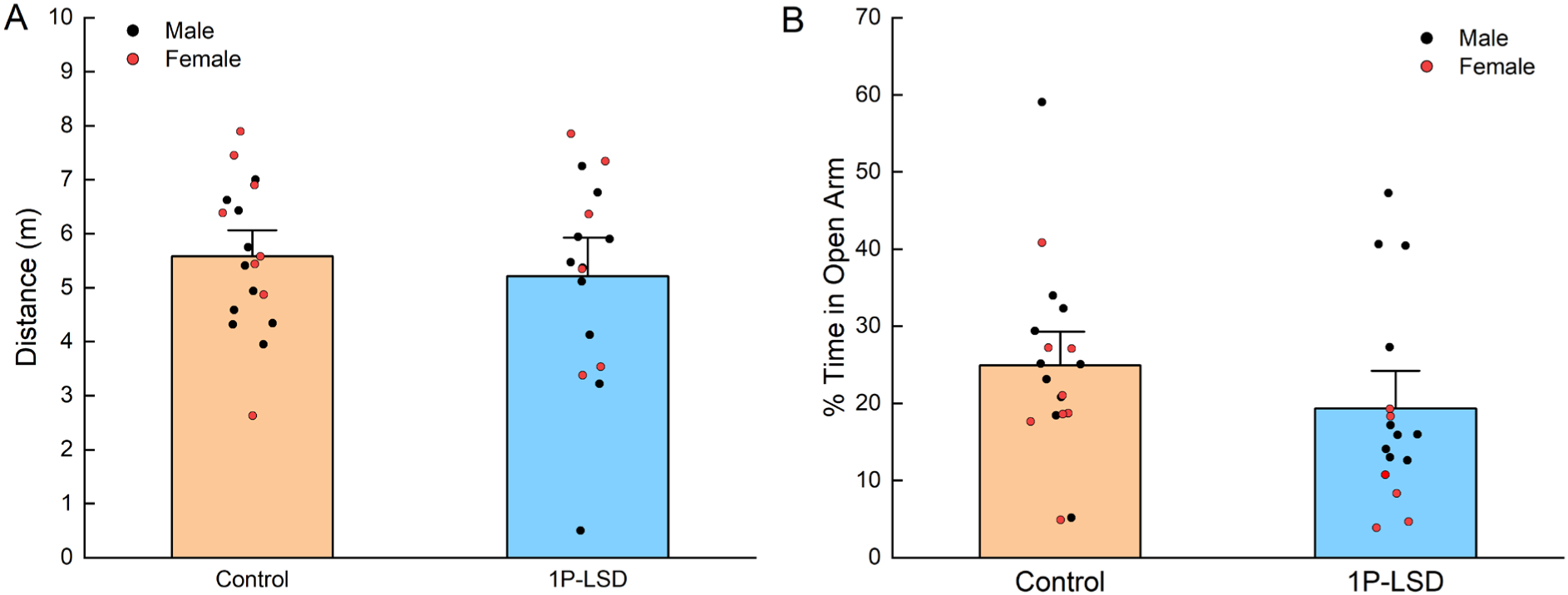
Effect of 1P-LSD treatment on distance travelled (A) and time spent in open arm **(B)** during a 5-minute test using the elevated plus maze. Data are presented as mean ± S.E.M (n = 16-18/treatment group). Individual male and female data points are shown as black and red symbols, respectively.

**Figure 5.**
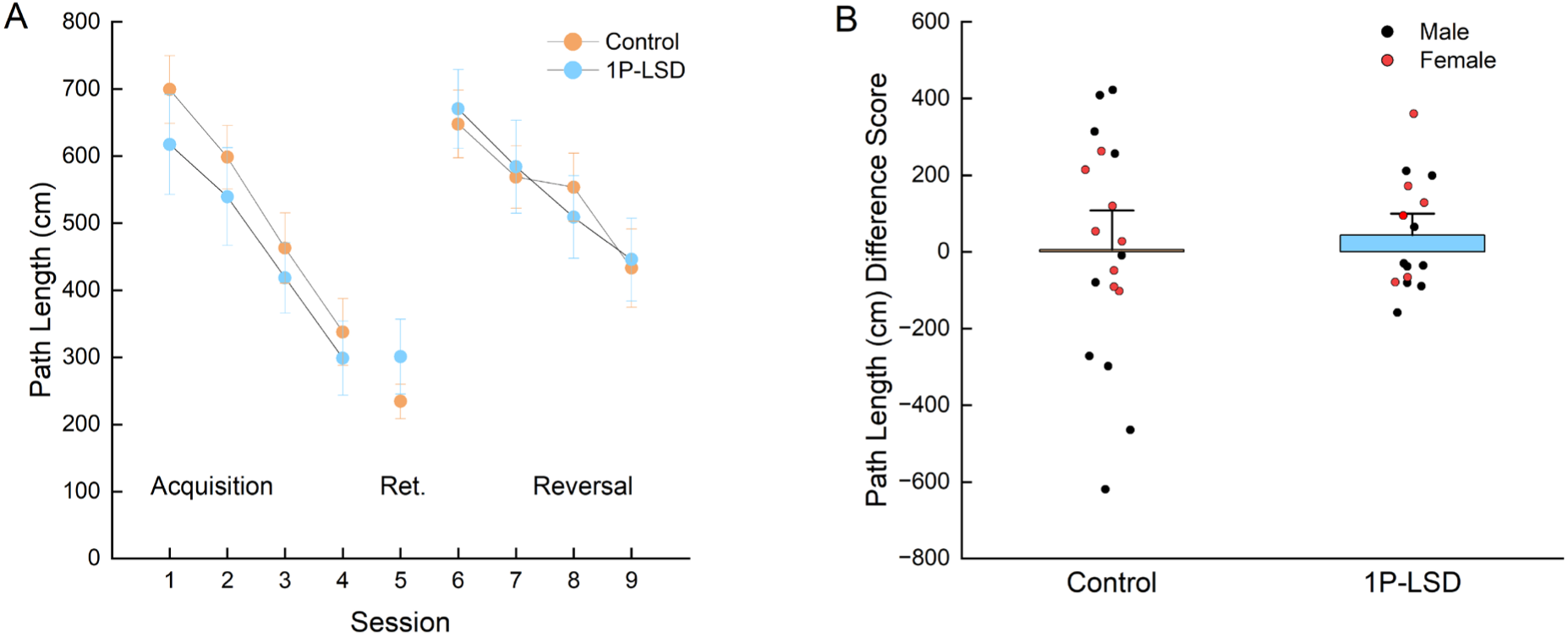
Effect of 1P-LSD treatment on Morris water maze performance, assessed as path length during the acquisition, retention (Ret.), and reversal phase (A). Spatial working memory was assessed using a match-to-sample variant of the MWM (B), measured as the difference in path length between trial 2 and trial 1. Data are presented as mean ± S.E.M (A, n = 16-18/treatment group; B, n = 15-18/treatment group). Individual male and female data points are shown as black and red symbols, respectively or presented in Supplementary Figure 2.

### 5. Active Avoidance Learning and Cognitive Flexibility

The effect of treatment on active avoidance performance measures is presented in Figure 6. During the acquisition phase, mice receiving 1P-LSD took less trials to reach criterion than the controls, however the effect did not reach significance (F_TX_(1,32)=3.015; *p*=0.092). During the reversal phase, 1P-LSD mice took significantly less trials to reach criterion compared to controls (F_TX_(1,32)=23.775; *p*<0.001) and made significantly less perseverative errors (F_TX_(1,32)=8.467; *p*=0.007).

**Figure 6.**
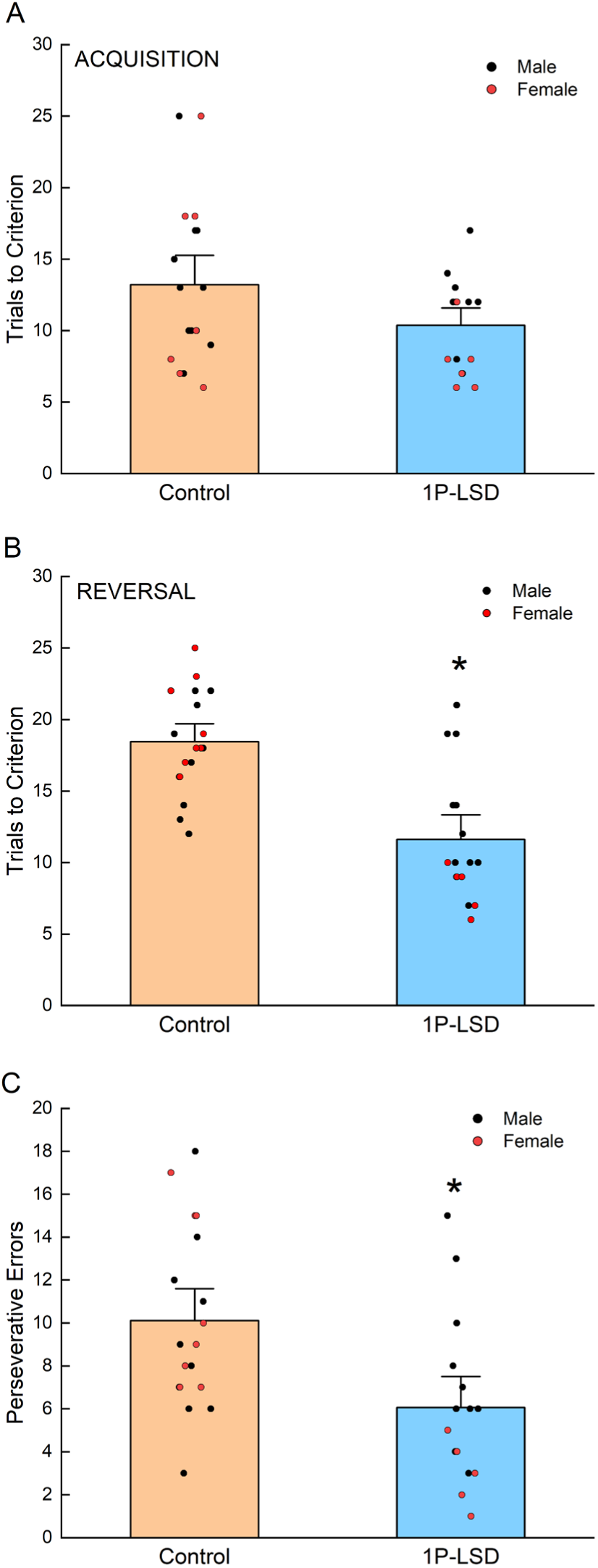
Effect of 1P-LSD treatment on active avoidance performance. Bar graphs depict number of trials to reach avoidance criterion during the acquisition phase (A) and the reversal phase (B), and perseverative errors committed during reversal (C). Data are presented as mean ± S.E.M (n = 16-18/treatment group). Individual male and female data points are shown as black and red symbols, respectively. * p < 0.05 versus vehicle.

### 6. Morris Water Maze and Match-to-Sample Water Maze

The effect of treatment on water maze performance measures is presented in Figure 7. Path length decreased with training sessions, supported by a main effect of Session during acquisition (F_SESSION_(1,3)=18.452; *p*<0.001) and reversal (F_SESSION_(1,3)=6.848; *p*<0.001). Treatment with 1P-LSD did not significantly affect path length in either the acquisition (F_TX_(1,32)=1.078; *p*=0.307), retention (F_TX_(1,32)=1.276; *p*=0.267), or the reversal phase (F_TX_(1,32)=0.001; *p*=0.977). During probe trials in both the acquisition and reversal phase, 1P-LSD did not affect time spent in the annulus 40 around the platform (data not shown)(Acquisition: F_TX_(1,32)=0.222; *p*=0.641; Reversal: F_TX_(1,32)=0.538; *p*=0.469).

**Figure 7.**
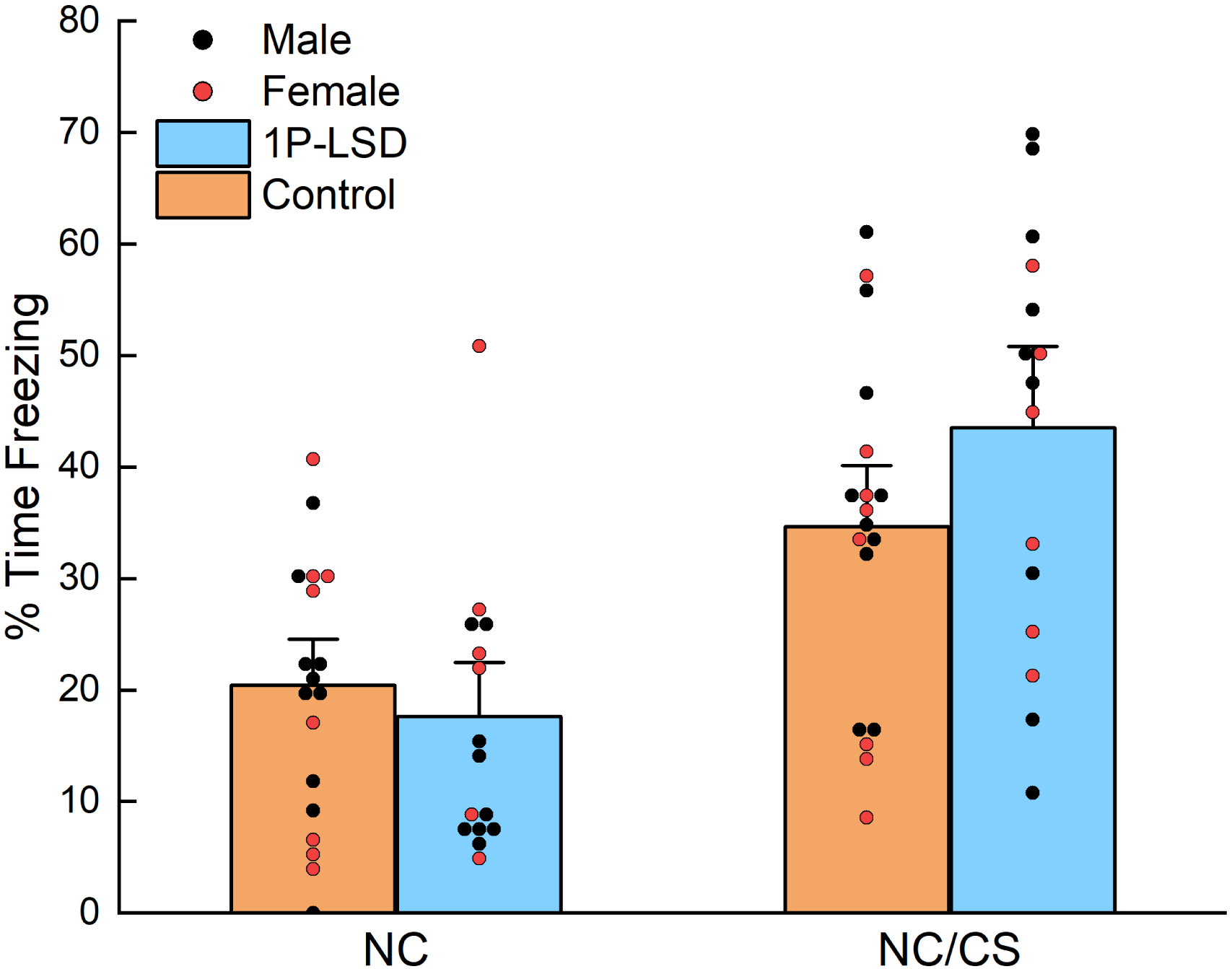
Effects of 1P-LSD treatment on fear conditioning performance. Bar graphs show prevalence of freezing behavior as percentage of time in the novel context (NC) (A) and when the conditioned stimulus was added (NC and CS) (B). Data are presented as mean ± S.E.M (n = 15-18/treatment group). Individual male and female data points are shown as black and red symbols, respectively.

In a variant of the Morris water maze designed to test spatial working memory (Figure 7B), there was no effect of treatment (F_TX_(1,31)=0.216; *p*=0.646). While group means did not differ, variance was lower in 1P-LSD-treated mice (Brown-Forsythe, *p*=0.047).

### 7. Fear Conditioning

The effect of treatment on fear conditioning is presented in Figure 7. During the novel context session, mice froze the same amount of time regardless of treatment, which was supported by a lack of main effect of treatment (F_TX_(1,31)=0.443; *p*=0.510). Similarly, during the novel context and conditioned stimulus session, mice responded similarly and there was no significant main effect of treatment (F_TX_(1,31)=0.2.212; *p*=0.147).

## Discussion

This study evaluated whether chronic, intermittent, low-dose 1P-LSD administration could improve age-related functional deficits in male and female mice. Our findings demonstrate that treatment with 1P-LSD improved balance and cognitive flexibility. However, it did not affect spontaneous activity, coordinated running, spatial learning and working memory, amygdala-dependent cognitive function, or anxiety-like behavior. Together, these findings indicate that the behavioral effects of chronic intermittent low-dose 1P-LSD are selective rather than global, varying across motor, cognitive and affective domains.

For motor function outcomes, chronic, intermittent treatment with low-dose 1P-LSD improved performance on the bridge walking task, while not impacting rotorod performance or spontaneous activity. These findings highlight the task-dependent nature of the motor effects produced by 1P-LSD. Although these behavioral tasks assess motor performance, they capture different aspects of motor function. Bridge walking primarily relies on balance and foot placement on a static, narrow surface. The rotorod test requires sustained, coordinated running and adds endurance and motor learning demands. Spontaneous activity reflects exploratory behavior in a novel environment. Performance on these tasks is also only weakly related across individual aged mice,^45^ so improvement in one does not necessarily predict improvement on another. Bridge performance alone cannot identify the neural substrate of an effect. However, bridge walking is strongly cerebellum dependent^46^ and age-related motor impairments have been linked to dysfunction of cerebellar inhibitory circuitry, particularly reduced firing of inhibitory Purkinje cells, the GABAergic output neurons of the cerebellar cortex.^18^ To our knowledge, post-acute effects of psychedelic compounds on motor function in aged animals have not been previously reported. Our findings suggest that chronic intermittent low-dose 1P-LSD can selectively improve specific aspects of motor function without producing generalized motor improvements.

A similar pattern of selectivity emerged across cognitive measures. Treatment with 1P-LSD significantly improved performance on the active avoidance task, with a larger, significant effect during the reversal phase. Reversal learning and perseveration are used as indices of cognitive flexibility as they require set-shifting behavior from a previously learned response. Inhibitory interneurons, particularly parvalbumin-expressing (PV+) subtypes within the orbitofrontal cortex (OFC) are critical for the feed-forward inhibition of associative learning tasks.^47^ Activation of the 5-HT2A receptor in the OFC of adult rats resulted in improved reversal learning and contributed to the beneficial cognitive effects of chronic citalopram treatment.^48^ While reversal learning performance alone does not fully define cognitive flexibility, the accompanying reduction in perseverative errors supports the interpretation that chronic 1P-LSD treatment enhanced the ability to disengage from a previously learned behavior rather than producing nonspecific improvements in learning and motivation.^49,50^ These results are consistent with previous reports demonstrating enhanced cognitive flexibility and reversal learning in mice following administration of the psychedelic compound N-(2-hydroxybenzyl)-4-cyano-2,5-dimethoxyphenethylamine.^51^ Although that study assessed behavior 2-3 weeks after a single high-dose administration, whereas the present study used a chronic intermittent low-dose treatment throughout the behavioral testing period, both studies reported improvements in cognitive flexibility, suggesting that this cognitive domain may be particularly responsive to psychedelic intervention.

In contrast, 1P-LSD exposure did not affect performance in the Morris water maze or the match-to-sample spatial working memory task. The dissociation between the outcomes of the active avoidance task and the water maze task suggests that the behavioral effects of 1P-LSD do not generalize across all cognitive domains or perhaps some domains are more difficult to improve after a certain age. Our results are consistent with a prior study demonstrating that low dose (1mg/kg) psilocin did not affect reinforced retrieval in a water maze task, though high dose (4mg/kg) did disrupt it.^52^ Although both active avoidance and water maze tests included a reversal phase, they engage distinct cognitive demands and neural circuits. Active avoidance reversal requires suppression of a previously reinforced behavioral response and rapid adaptation to set shifting, whereas water maze reversal depends on modifying an established spatial representation over repeated training sessions. Such selectivity has precedent in aging studies and the psychedelic literature, where effects on cognitive flexibility do not necessarily extend to spatial learning or all forms of reversal learning.^53,54^ Spatial working memory, assessed with a match-to-sample variant of the water maze, was likewise unaffected by 1P-LSD. This is consistent with a prior study using a chronic intermittent low-dose regimen of dimethyltryptamine (DMT) which did not affect working memory in a spontaneous alternation task.^55^ Fear conditioning was also not affected by 1P-LSD treatment. Psychedelic effects on fear memory may be dependent on timing, with psilocybin enhancing fear extinction when administered acutely before extinction training, but produced no behavioral change when given before fear learning,^56^ and the suppression of cued freezing by 4-iodo-2,5-dimethoxyamphetamine (DOI) was absent when animals were re-tested 24 hours later.^57^ Importantly, the present protocol did not include an extinction phase, and therefore the behavioral process most consistently influenced by psychedelic compounds was not directly assessed. Chronic intermittent low-dose DMT enhanced fear extinction when rats were tested between dosing.^55^ Although repeated low-dose psychedelic administration can influence fear-related processes under some conditions, whether chronic intermittent low-dose 1P-LSD can modulate them in aged mice remains to be determined. Altogether, these findings support a 1P-LSD-selective influence on specific executive processes rather than broad cognitive enhancement.

Treatment did not affect spontaneous locomotion or anxiety-like behavior. The absence of treatment effects on general locomotor activity indicates that improvements in bridge walking and active avoidance cannot be attributed to nonspecific increases in arousal and motor drive. Previous studies have shown that acute psychedelic exposure leads to anxiogenic effects, including a dose-dependent reduction in open field center time following psilocybin,^58^ and across five independent laboratories, psilocybin acutely increased anxiety- and avoidance-related behavior.^59^ Persistent effects of psilocybin or LSD following drug clearance are often absent on these behaviors, particularly in unstressed animals^59,60^ Because behavioral testing occurred at least 18 h after dosing and mice were not subjected to chronic stress, the overall lack of effects on anxiety-like measures was not unexpected.

Although sex was included as a biological variable, the study was not designed or powered to evaluate treatment-by-sex interactions. Nevertheless, several observations warrant consideration in future studies, especially in the context of gerotherapeutic interventions, where treatment outcomes are often sex-dependent.^61–63^ Females outperformed males on bridge walking, exhibited reduced freezing during fear conditioning, and spent less time in the open arms of the elevated plus maze. In addition, the improvement observed during active avoidance reversal appeared more pronounced in females than in males. A similar sex-dependent response with larger effects in females was reported for hyperbaric oxygen therapy, which improved cognitive flexibility and associative learning in female but not male 5xFAD mice.^64^ One possibility is that although our mice were age-matched, males and females were at different stages of brain aging when treatment began.^65^ Vehicle-treated females and males performed similarly on reversal, so any such difference would lie in the underlying circuits rather than in baseline performance. Because sample sizes for interaction were limited, these findings should be considered exploratory and hypothesis-generating. It remains possible that the threshold dose selected for this study falls at a different position on the dose-response curve in females than in males. Evidence on this point is mixed, since DOI induced more head twitches in female than in male C57BL/6 mice,^66^ whereas a dose-response study of DOI, LSD, and psilocybin found similar potencies in both sexes, with larger female responses only at high doses.^67^

Several limitations should be considered when interpreting these findings. First, the study did not include a young comparison cohort. While this does not affect interpretation of treatment effects within the aged animals, it precludes determining whether the observed improvements represent reversal of age-related deficits, preservation of function, or behavioral modulation independent of aging. The extent to which 1P-LSD restores performance toward youthful levels cannot be determined. Second, only a single dose and dosing schedule were tested. The selected dose was based on an HTR study conducted in aged male mice, and the pharmacodynamic response may differ in females. Although behavioral assessments occurred at least 18 h after dosing and therefore likely represent persistent rather than acute drug effects, the influence of repeated dosing during the testing period cannot be excluded. Given the short plasma half-life of LSD in mice, the parent compound would have been eliminated well before testing.^68^ Direct quantification of plasma LSD following 1P-LSD administration has been performed in rats rather than mice,^35^ and although 1P-LSD binds 5-HT2A receptors weakly,^35^ our data demonstrate that it produced a dose-dependent HTR, indicating that deacylation also occurs in mice. Neither conversion nor clearance has been characterized in aged animals and was not tested in the current study. Finally, although the behavioral battery was motivated by the hypothesis that age-related declines in inhibitory signaling contribute to functional impairment, inhibitory function was not measured directly. Therefore, the proposed relationship between 1P-LSD treatment, inhibitory circuitry and behavioral improvement remains speculative and awaits direct experimental validation.

## Conclusions

Chronic intermittent low-dose 1P-LSD selectively altered behavior in aged mice, improving balance and cognitive flexibility while leaving other cognitive, motor, and anxiety-like measures unchanged. The effects were task-specific even within behavioral domains, indicating that low-dose psychedelic administration does not produce generalized enhancement across motor, cognitive or affective functions. Instead, these findings suggest that chronic intermittent 1P-LSD preferentially influences specific neural processes involved in balance and cognitive flexibility. Future studies should determine the mechanisms underlying these selective effects and establish how dose, treatment schedule, and sex influence responsiveness to chronic low-dose psychedelic treatment.

---

**Figure S1.**
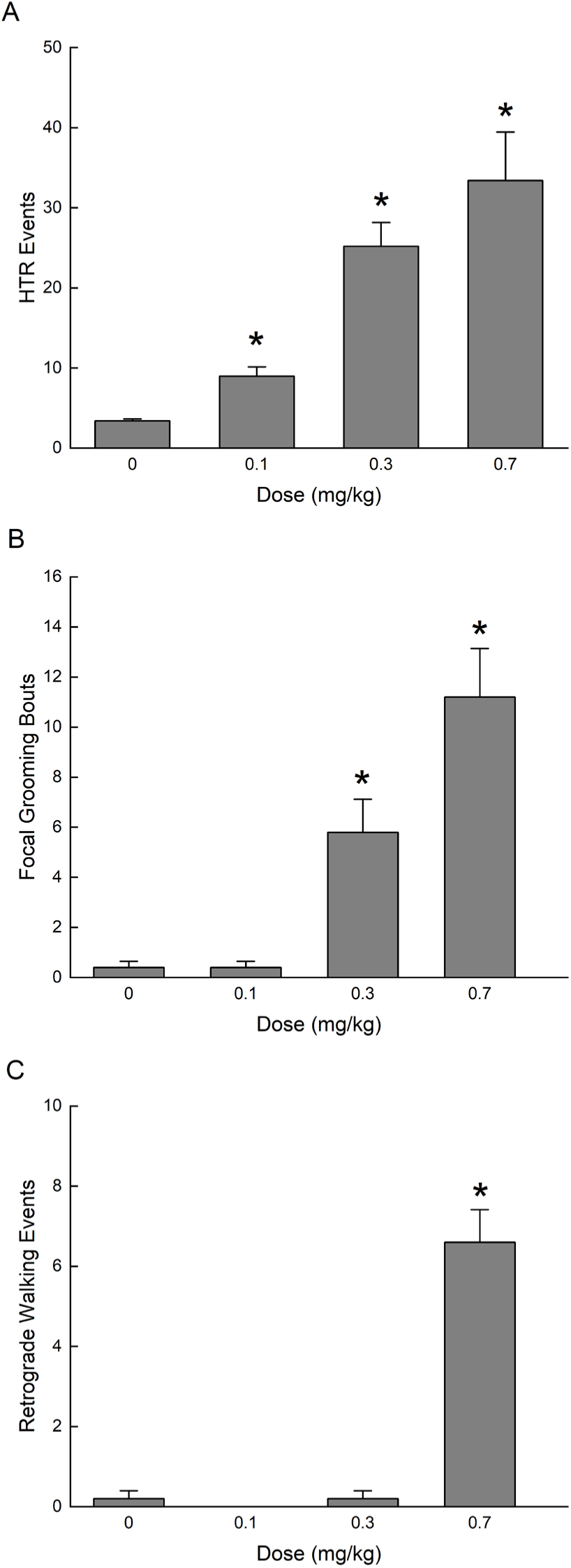
Dose-dependent effects of 1P-LSD on psychedelic-associated behaviors, assessed as head twitch response events (A), focal grooming (B), and retrograde walking events (C). Bar graphs show number of events occurring during a 30-minute period. * p > 0.05 compared to vehicle (dose = 0). Friedmans’s test was used because data did not meet assumptions for parametric tests. Data are presented as mean ± S.E.M (N = 5).

**Figure S2.**
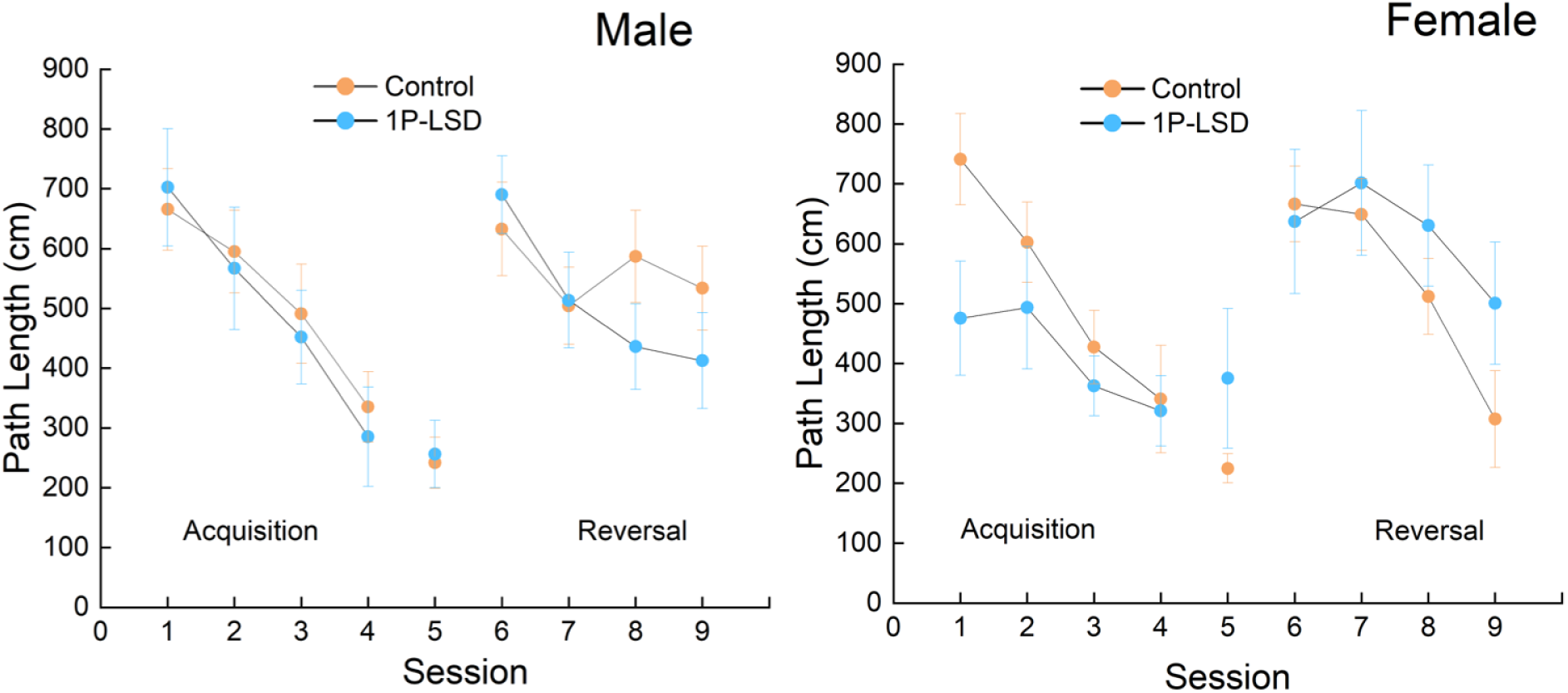
Effect of 1P-LSD treatment on Morris water maze performance, assessed as path length during the acquisition, retention (session 5), and reversal phase in males and females. Data are presented as mean ± S.E.M (n = 8-9/treatment group).

## Notes

**Sources of Funding:** This work was supported by the National Institutes of Health/National Institute on Aging (T32 AG020494).

### Competing Interest Statement

The authors have declared no competing interest.

